# Physiological lipid peroxidation drives epidermal differentiation and links cornification to ferroptosis

**DOI:** 10.64898/2026.12.03.770520

**Authors:** Nina Kuprasertkul, Chase Chen, Claudia T. Magahis, Ashley S. Anderson, Jimmy P. Xu, Sixia Huang, Shaun Egolf, Deborah Minzaghi, Quang-Minh Dang, Jessica L. Ayers, Leo Wang, Cory L. Simpson, Elizabeth A. Grice, Clementina A. Mesaros, Pantelis Rompolas, Kathryn E. Wellen, Brian C. Capell

**Author notes:** Address correspondence to: Brian C. Capell, Department of Dermatology; University of Pennsylvania Perelman School of Medicine, Philadelphia, PA 19104, USA. **Abbreviations**: GPX4 (glutathione peroxidase 4), ER (endoplasmic reticulum), 4-HNE (4-hydroxynonenal), NHEK (normal human epidermal keratinocyte), UPR (unfolded protein response).

## Abstract

Ferroptosis is an evolutionarily conserved form of regulated cell death driven by iron-dependent lipid peroxidation, yet its contribution to normal tissue physiology remains incompletely understood. Epidermal differentiation culminates in cornification, a specialized form of non-apoptotic cell death essential for skin barrier formation. Here, we identify lipid peroxidation as a physiological regulator of epidermal differentiation and uncover mechanistic links between cornification and ferroptosis. Analysis of normal human epidermis revealed a progressive shift toward a pro-peroxidative state during keratinocyte differentiation. Pharmacological inhibition of glutathione peroxidase 4 (GPX4) induced transcriptional programs associated with cornification and remodeled the keratinocyte lipidome, increasing barrier-associated ceramides and hexosylceramides. Conversely, lipoxygenase inhibition attenuated differentiation-associated gene expression. Mechanistically, GPX4 inhibition induced endoplasmic reticulum (ER) lipid peroxidation, activation of the unfolded protein response, and release of ER calcium stores, with calcium mobilization prevented by the lipid radical-trapping antioxidant liproxstatin-1. In vivo, epidermal deletion of *Gpx4* induced cornification-associated gene expression and hyperkeratosis, while topical GPX4 inhibition promoted epidermal differentiation. In human organotypic epidermis, GPX4 inhibition induced premature cornification and dyskeratosis, phenotypes reversed by ferrostatin-1. Collectively, these findings reveal a physiological role for lipid peroxidation in coordinating epidermal differentiation, lipid remodeling, and calcium signaling. We propose that epidermal cornification may represent a physiological form of ferroptotic cell death, whereby the epidermis harnesses potentially lethal lipid oxidation to generate a functional tissue barrier. These findings establish a conceptual framework for investigating lipid peroxidation as a regulator of epithelial cell fate and a potential therapeutic target in skin disease.

## LETTER

Cornification, a non-apoptotic form of keratinocyte death characterized by extensive changes in lipid metabolism (Matsui and Amagai, 2015). Aberrant cornification defines epidermal differentiation disorders and underlies diseases from atopic dermatitis to skin cancers (Akiyama et al., 2025). Elevated intracellular calcium triggers death during cornification, yet the upstream mechanisms driving calcium release remain unclear (Matsui et al., 2021). Furthermore, how death by “corneoptosis” relates to other forms of programmed cell death is not well understood.

Ferroptosis is an evolutionarily conserved form of regulated cell death driven by lipid peroxide accumulation (Stockwell et al., 2017). Ferroptosis has been implicated in psoriatic inflammation, UV damage, and the balance between melanoma differentiation and metastasis (Reznik et al., 2025). However, its role in normal epidermal differentiation remains undefined. We previously reported that 4-hydroxynonenal (4-HNE), a marker of lipid peroxidation, increased in with differentiation in human epidermis (Egolf et al., 2021). We therefore asked whether lipid peroxidation drives terminal keratinocyte differentiation.

In normal human skin, ferroptosis inhibitors (*GPX4, FTH1, FTL*) were enriched basally and inducers (*TFRC, ALOX12B, ALOXE3*) apically, indicating a gradient of ferroptosis execution coinciding with differentiation (Figure 1a). Accordingly, ferroptotic markers increased in a time-dependent manner upon calcium-induced differentiation of normal human epidermal keratinocytes (NHEKs) (Figure 1b).

**Figure 1.**
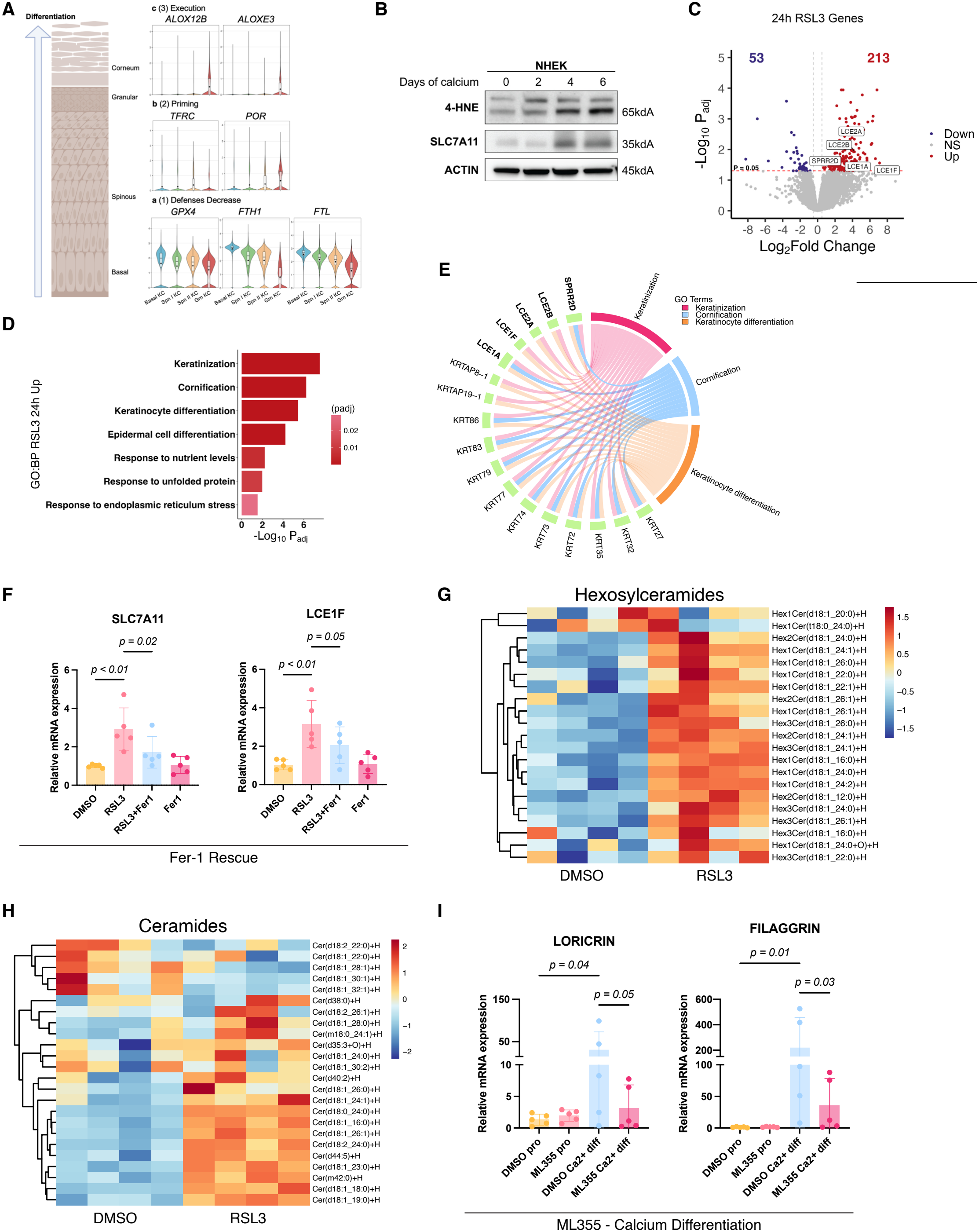
Lipid peroxide accumulation drives keratinocyte differentiation transcriptionally and metabolically. (**a**) Analysis of a normal human skin scRNA-seq atlas for expression of ferroptosis-related genes across epidermal differentiation (**b**) Western Blot of NHEKs differentiated with calcium at indicated time points. (**c**) Bulk RNA-seq volcano plot of vehicle- or RSL3-treated NHEKS for 24h. (**d**) GO analysis of upregulated genes from (c). (**e**) Chord plot demonstrating genes enriched in top GO terms from (B). (**f**) qPCR in NHEKs treated with DMSO, RSL3, RSL3 + Fer1, or Fer1 for 24 hours. One-way ANOVA performed. (**g**) Enriched hexosylceramides in 24 hour RSL3-treated NHEKs compared to vehicle. (**h**) Enriched ceramides in 24h RSL3-treated NHEKs compared to vehicle. (**i**) qPCR in proliferating or 6 day calcium differentiated NHEKs treated with ML355 or vehicle. One-way ANOVA performed. RSL3 and Fer-1 = 1μM. ML355 = 4μM. HETE-PE = 20μM. Log2FC cutoffs = 0.5. padj = adjusted p-value. Bar graph data shown as mean ± SD. Each dot represents an individual human donor: for (b), data representative of at least n = 3 donors per condition; for (c-e) and (g-h), n = 4 donors per condition; for (f) and (i), n = 5 donors per condition.

RSL3, a GPX4 inhibitor, reduced NHEK viability, an effect partially rescued by the lipid peroxidation inhibitor ferrostatin-1 (Fer-1) (Supplementary Figure S1a) (Stockwell et al., 2017). RNA-sequencing of RSL3-treated NHEKs revealed downregulation of immune and cell cycle genes (Supplementary Figure S1b), and upregulation of cornification genes (Figure 1c, d, and e, and Supplementary Table 1). Fer-1 also reversed induction of *SLC7A11* and the cornified envelope gene *LCE1F* (Figure 1f).

Lipidomics showed enrichment of ceramides and hexosylceramides with RSL3, critical for barrier formation and differentiation (Figure 1g and h, and Supplementary Figure S1c and d) (Shin et al., 2022). Ceramides were the key discriminating factors differentiating RSL3-treated from DMSO-treated and calcium-induced keratinocytes (Supplementary Figure S1e). Phospholipids, particularly polyunsaturated fatty acids, were depleted, consistent with having undergone peroxidation (Supplementary Figure S1f and g) (Reznik et al., 2025; Stockwell et al., 2017). Thus, lipid peroxidation and ferroptosis initiation in keratinocytes rewires transcriptional and metabolic profiles to promote cornification.

We then asked whether ferroptosis was required for differentiation. Fer-1 did not attenuate *LORICRIN (LOR)* or *FILAGGRIN (FLG)* expression in NHEKs after 6 days of calcium-induced differentiation (Supplementary Figure S2a and b). This may reflect limitations of the calcium differentiation model (Supplementary Figure S2c, d, and e). Calcium signaling from internal cellular compartments may also be downstream of lipid peroxidation whereby exogenous calcium bypasses this (Pedrera et al., 2021). Nonetheless, the 12-lipoxygenase (ALOX12) inhibitor ML355 reduced expression of *LOR* and *FLG* in calcium-treated keratinocytes, indicating a requirement for pro-ferroptotic lipoxygenases in this model (Figure 1i) (Reznik et al., 2025).

To capture events preceding cornification, we sequenced RNA from NHEKs treated with RSL3 for 6 hours (Supplementary Table 2). We observed an upregulation of ferroptotic compensation genes such as *AIFM2*, and NRF2 targets such as *AKR1C1* (Figure 2a and Supplementary Table 2) (Stockwell et al., 2017). GO analysis identified enrichment of endoplasmic reticulum (ER) stress response pathways, particularly the unfolded protein response (Figure 2b and c, Supplementary Figure S3a). ER stress genes were upregulated at both timepoints, suggesting a central role (Supplementary Figure S3, b to d).

**Figure 2.**
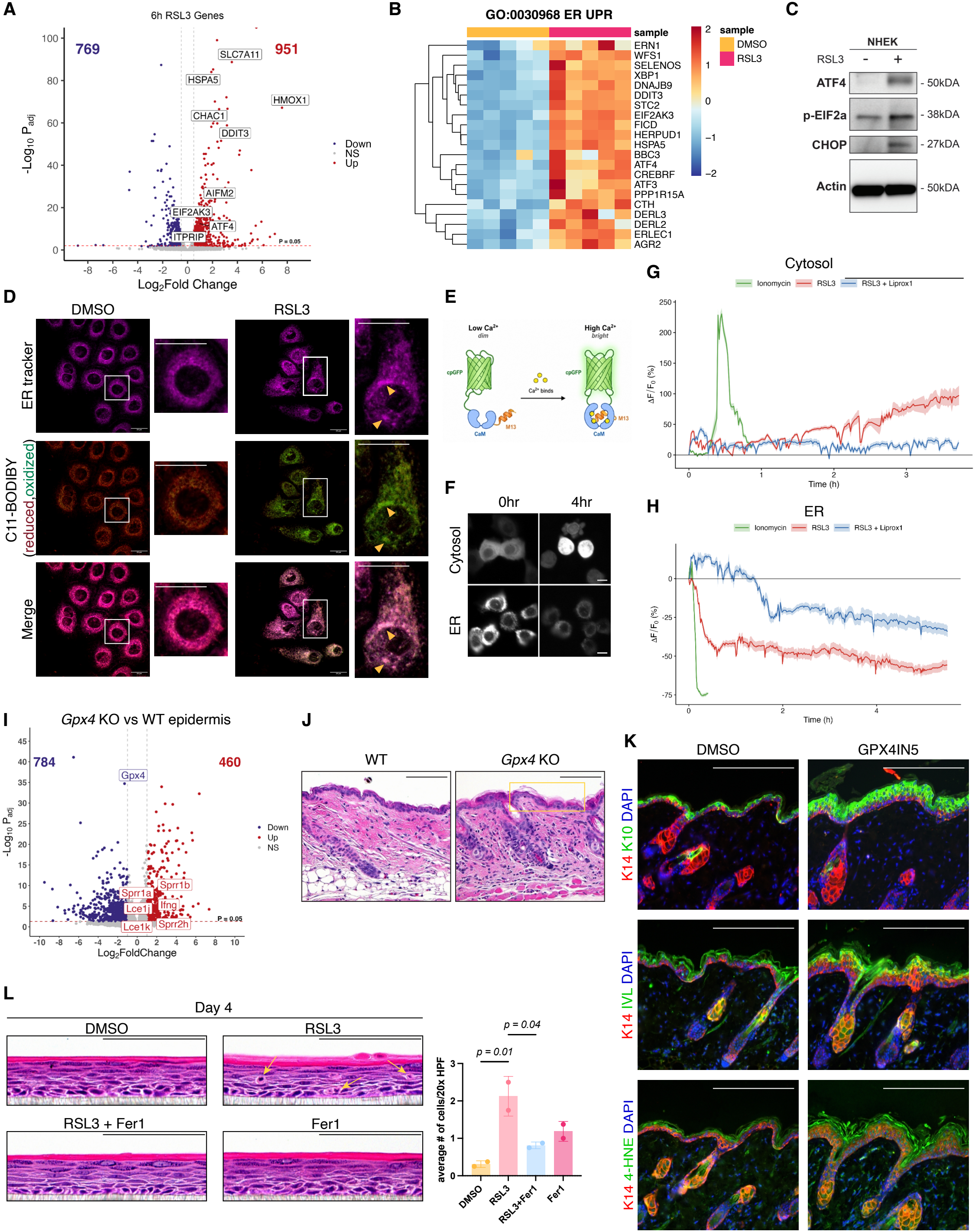
Lipid peroxidation leads to ER stress, calcium release, and induction of differentiation. (**a**) Volcano plot from bulk RNA-seq of vehicle or RSL3-treated NHEKs for 6 hours. (**b**) Genes enriched in the GO term endoplasmic reticulum unfolded protein response (ER UPR) from upregulated genes from (a). (**c**) Western Blot for ER stress proteins in NHEKs treated with RSL3 for 6 hours. (**d**) Confocal microscopy of NHEKs treated with DMSO or RSL3 for 24 hours and stained with ER-Tracker Green (BODIPY FL Glibenclamide) and C11-BODIPY. White box depicts cell inset shown on right. Yellow areas point to ER disruption colocalized with lipid peroxidation. (**e**) Schematic of live-cell GCaMP reporters, in which Ca^2+^ binding increases fluorescence (**f-h**) Representative images and quantification of cytosolic and ER GCaMP signal in N/TERT-2G keratinocytes treated with 1μM ionomycin, 10μM RSL3, 10μM RSL3 + 1μM Lip-1 for 0h or 4h. Fluorescence over time shown as ΔF/F₀ (%). Data shown as mean ± SEM. (**i**) Volcano plot from bulk RNA-seq of WT or *Gpx4* KO mice epidermis at 3 weeks of age. (**j**) H&E of WT and *Gpx4* KO mice at 3 weeks of age. Yellow box depicts hyperkeratotic stratum corneum. (**k**) IF of WT mice treated topically with DMSO or GPX4-IN5 (500μM) once daily for 5 days. (**l**) H&E of human epidermal equivalents (HEEs) grown from NHEKs and treated with DMSO, RSL3, RSL3 + Fer-1, or Fer-1 every other day from Day 4. Yellow arrows point to dyskeratotic keratinocytes, quantification of these cells on right. One-way ANOVA performed. RSL3 and Fer-1 = 1μM. Log2FC cutoffs = 1. padj = adjusted p-value. Scale bar = 100μm. For (a-b), n = 5 donors per condition; for (c-d), data representative of at least n = 3 donors per condition; for (e-h), data representative of n ≥ 10 cells per condition; for (i-j) n = 6 mice per genotype, images representative of at least 4 independent litters; for (k), n = 4 mice per group; for (l), n = 2 donors per condition.

The ER is the initial site of lipid peroxidation during ferroptosis, and lipid peroxides can promote membrane damage (Pedrera et al., 2021). ER-tracker staining of RSL3-treated NHEKs revealed distinct puncta, indicative of a disrupted ER network that co-localized with C11-BODIPY-labeled lipid peroxidation (Figure 2d). Employing GCaMP, a genetically encoded calcium indicator, we demonstrated cytosolic calcium increase after 4 hours of RSL3 (Figure 2, e to g). ER-lumen-localized GCaMP traced the efflux to the ER, and release was rescued by liproxstatin-1 (Figure 2, g and h). We also noted upregulation of calcium channel genes (*ATP2A1*, *TRPV* family, *ORAI* family) (Supplementary Figure S3e, Supplementary Table 1). These data indicate that GPX4 inhibition drives ER membrane lipid peroxidation, ER stress, and calcium efflux, linking lipid peroxidation to the calcium surge that triggers cornification.

Because 2D models do not fully cornify, we obtained skin-specific *Gpx4* KO mice (Krt14-Cre *Gpx4* KO) (Supplementary Figure S4a) (Sengupta et al., 2013). *Gpx4* KO epidermis exhibited upregulation of LCE and small proline-rich protein cornification genes and hyperkeratosis (Figure 2i and j). RNA-sequencing showed enrichment of skin development and keratinization (Supplementary Figure S4b). Topically applying GPX4IN5, a GPX4 inhibitor, in wildtype mice led to increased expression of spinous and granular markers and increased 4-HNE (Figure 2k and Supplementary Figure S4c). In human epidermal equivalents, RSL3 thickened the stratum corneum and produced prematurely cornified, dying dyskeratotic keratinocytes, changes that were reversed with Fer-1 (Figure 2l and Supplementary Figure S4d). Overall, these data indicate that engaging lipid peroxidation and ferroptotic signaling through GPX4 inhibition promotes terminal differentiation in mature epidermis, and that dysregulation can drive aberrant differentiation.

## DISCUSSION

Physiological roles for ferroptosis have recently been described (Co et al., 2024). Our data demonstrate that lipid peroxidation in the skin elicits a transcriptional and metabolic response resembling cornification, including enrichment of ceramides crucial to barrier formation (Shin et al., 2022). Given that RSL3 induced cornification genes within 24 hours, a response not seen with high calcium, induction of lipid peroxidation may offer a novel model of *in vitro* cornification. Mechanistically, our data indicate that ER membrane peroxidation initiates an ER stress response and calcium efflux that promotes cornification and keratinocyte death, consistent with reports linking ferroptosis and calcium signaling (Pedrera et al., 2021). Finally, while inducing ferroptosis systemically poses challenges (Reznik et al., 2025), we demonstrated feasibility of topical lipid peroxidation modulation in human organotypic epidermis and mice, supporting its potential for skin disease therapeutics.

Collectively, our studies revealed that lipid peroxidation can drive terminal keratinocyte differentiation and support a model of cornification as a physiological form of ferroptotic cell death. Future studies will determine whether modulation of lipid peroxidation could serve as a therapeutic strategy for conditions ranging from epidermal differentiation disorders to skin cancers (Akiyama et al., 2025).

## Ethics

Human primary cell lines were obtained deidentified from the University of Pennsylvania SBDRC. Collection of animal tissue samples for this study was approved as part of the study protocol. This animal study was approved by the Institutional Animal Care and Use Committee of the University of Pennsylvania (Protocol #806119).

## Data Availability

The authors affirm that all data necessary for confirming the conclusions of the article are present within the article, figures, and tables. Full differential expression results have been included as supplementary tables. RNA sequencing data is available at the Gene Expression Omnibus (GEO) under accession GSE353930.

## Acknowledgements

The authors would like to thank Drs. Eun-Kyung Ko and Alex Maldonado-López for experimental advice. This work was supported by grants from the NIH (K08AR070289, R01AR077615), the Prevent Cancer Foundation, and the American Institute for Cancer Research to B.C.C., the Foundation for Ichthyosis & Related Skin Types to B.C.C and C.L.S., NIH grants T32GM007170 and T32AR007465 to N.K., K08AR075846 and R03AR082896 to C.L.S., P30ES013508 to CM, and NIH SIG (Shared Instrumentation Grant) S10OD038384 to P.R. Additional support was provided by the Penn Skin Biology and Diseases Resource-based Center, funded by NIH/NIAMS grant P30-AR069589 (PI: Grice) and the Department of Dermatology of University of Pennsylvania Perelman School of Medicine.

## Author Contributions

Conceptualization: NK, KEW, BCC; Data Curation: NK, KEW, BCC; Formal Analysis: NK, CC, CM; Funding Acquisition: KEW, BCC, CLS, PR, LW, CM, EG; Equipment/Reagents: CLS, JLA, LW, PR; Investigation: NK, CC, CTM, JPX, DM, SE, SH, AA, QMD; Methodology: NK, CM, KEW, BCC; Supervision: KEW, BCC; Validation: NK, CC; Visualization: NK; Writing - Original Draft Preparation: NK, BCC; Writing - Review and Editing: all authors.

## Declaration of Generative Artificial Intelligence (AI) or Large Language Models (LLMs)

Claude (Opus 5) was used to assist with language editing and grammar refinement. All suggestions were reviewed, verified, and edited by the authors, who take full responsibility for the accuracy and integrity of the manuscript content.

## SUPPLEMENTARY MATERIALS

## MATERIALS AND METHODS

### Sex as a biological variable

Given that keratinocytes *in vitro* are obtained from neonatal foreskin, we were only able to use male donors for cell culture work. Nevertheless, for *in vivo* work, our study utilized both male and female mice in roughly equal ratios and reported similar findings for both sexes.

### Murine models

Mice were maintained on either a mixed C57BL/6 background (*Gpx4* KO) or FVB (wild-type mice for topical studies) on a standard 12 hr light-dark cycle and given food/water *ad libitum* unless otherwise indicated. Mice carrying loxP sites flanking exons 2-4 of *Gpx4* (Jackson Laboratory 027964; *Gpx4*^fl/fl^) were crossed with Krt14-Cre transgenic mice (Jackson Laboratory 018964). Krt14-Cre: *Gpx4*^fl/fl^ (*Gpx4* KO) were considered knockouts. Unless noted otherwise, age and sex-matched littermates lacking Krt14-Cre and homozygous for the *Gpx4* alleles were used as controls. For topical studies, wild-type female FVB mice shaved dorsal backs were treated with indicated drugs for 5 days. Tail snips of mice were taken for genotyping. Genotyping was performed with a Phire Tissue Direct PCR Kit (Thermo Scientific F-170L) with the following primers: *Cre*-F (5’ GAACCTGATGGACATGTTCAGG 3’), *Cre*-R (5’ AGTGCGTTCGAACGCTAGAGCCTGT 3’), *Gpx4*-WT F (5’ CTGCAACAGCTCCGAGTTC 3’), *Gpx4*-fl F (5’ CCAGTAAGCAGTGGGTTCTC 3’), *Gpx4* common R (5’ CGGTGCCAAAGAAAGAAAGT 3’). For Cre genotyping the following cycling conditions were used: 95°C for 2 min; [95°C for 30 sec, 60°C for 30 sec, 72°C for 30 sec] for 30 cycles; 72°C for 5 min. For *Gpx4* genotyping the following cycling conditions were used: 94°C for 2 min; [94°C for 15 sec, 65°C for 15 sec, 68°C for 30 sec] for 8 cycles; [94°C for 15 sec, 60°C for 15 sec] for 27 cycles.

### Normal human epidermal keratinocyte (NHEK) culture

Proliferating primary NHEKs were isolated from deidentified discarded neonatal foreskin donors provided by Core B (Skin Translational Research Core (STaR)) of the Penn Skin Biology and Diseases Resource-based Center (SBDRC). NHEKs were cultured in NHEK media, i.e. a sterile filtered 50:50 mix of 1× keratinocyte serum-free medium (Gibco 17005042) supplemented with human recombinant epidermal growth factor (Gibco 10450-013) and bovine pituitary extract (Gibco 13028-014) combined with Medium 154 (Gibco M154500) supplemented with human keratinocyte growth supplement (Gibco S10015) and 1% 10,000 U/mL penicillin-streptomycin at 37°C with 5% CO_2_. All proliferating NHEKs were cultured in NHEK medium under normal conditions. NHEKs were maintained at 50-70% confluency and were between passages 5-7 when used for experiments. For differentiating NHEKs, NHEKs were switched to NHEK media supplemented with 1.22 mM CaCl_2_ for 2-6 days and collected. To induce or inhibit ferroptosis, various small molecule inhibitors were used as detailed at the timepoints and concentrations indicated in the figures or figure legends.

### N-TERT/2G culture and GCaMP cell line generation

N-TERT/2G cells were cultured in keratinocyte serum-free medium (Gibco 17005042) supplemented with human recombinant epidermal growth factor (Gibco 10450-013), bovine pituitary extract (Gibco 13028-014), 0.4mM CaCl2, and 1% 10,000 U/mL penicillin-streptomycin at 37°C with 5% CO2 (Dickson et al., 2000). GCaMP expressing N/TERT-2G keratinocytes were generated previously by retroviral transduction (Zaver et al., 2023) and cultured under the same conditions. Cells were seeded onto 27mm glass bottom dish (Thermo 150682). The following day cells were treated with either 1μM Ionomycin, 10μM RSL3, or 10μM RSL3+1μM Liprox-1 prior to image acquisition. Cells were imaged on Olympus IX81.

### Calcium imaging analysis

Time-lapse images (1 frame/min) were analyzed in Python. Cells were segmented in each frame with Cellpose (cyto3 model) (Stringer et al., 2021) and tracked across frames by centroid position, and the mean pixel intensity within each cell mask was measured over time. ΔF/F₀ (%) was calculated per cell as (F − F₀)/F₀ × 100, where F₀ was the intensity in the first frame after drug addition (or the first pre-treatment frame for ionomycin). Data are shown as mean ± SEM of neighboring cells in a single field (n ≥ 10 cells per condition).

### Live cell confocal microscopy

Cells were seeded onto 35mm glass bottom dishes (Cellvis, Cat # D35-20-1.5-N; pre-coated with 0.1% gelatin for 45 min at 37°C) in clear ATCC NHEK media. The following day cells were treated with either 1μM DMSO or RSL3 for 24 hours. Prior to imaging cells were stained with 1μM ER tracker dye (Thermo Fisher E34251) and 5μM of C11-BODIPY dye (ThermoFisher D3861) for 15 min at 37°C. Cells were imaged on Zeiss Confocal Microscope.

### Immunoblotting

Protein was extracted from mouse epidermis or human cells as described above. Lysates were quantified with Quick Start Bradford 1X Dye Reagent (Bio-Rad 50000205) and maximum protein quantity (20-30μg) per sample set was used. Lysates were boiled for 5 min at 98°C, loaded on a 4-20% SDS-polyacrylamide gel, and transferred to a polyvinylidene difluoride membrane for 1hr at 100V at 4°C. The membrane was blocked with 5% milk at RT for 1hr and then blotted with the primary antibodies listed in Supplementary Table 3 overnight at 4°C. Horseradish peroxidase (HRP)-conjugated secondary antibodies at 1:5000 (Cell Signaling Anti-Rabbit IgG 7074 and Anti-Mouse IgG 7076) and ECL Prime Western Blotting Detection Reagents (Amersham RPN 2232) were used for detection. Membranes were imaged on a ChemiDoc Imaging system (Bio-Rad).

### Histology

For adult mice, upper dorsal and ventral whole skin or tongue tissues were dissected. Tissues were fixed in 4% paraformaldehyde (Thermo Scientific J19943-K2) overnight at 4°C. Afterwards, tissues were bisected and placed in 70% histology grade EtOH and processed into formalin-fixed paraffin-embedded (FFPE) blocks by Core A (Cutaneous Phenomics and Transcriptomics) of the Penn Skin Biology and Diseases Resource-based Center (SBDRC). All H&E staining was performed by the SBDRC and imaged with a Leica DM6B Microscope.

### Immunofluorescence staining

Staining was performed as previously described with slight modifications (Kuprasertkul et al., 2026). Briefly, after baking and deparaffinization, slides were treated with antigen-unmasking solution (citric acid 1:100, Vector Laboratories H-3300) for 15 minutes at 95°C, then treated with 0.5% Triton-X in TBST for 5 minutes. Protein block was applied for 1 hour, and primary antibodies (Supplemental Table 4) were used overnight at 4°C. Secondary antibody diluted 1:1000 was applied for 1 hour. Secondary antibodies included Alexa Fluor 488 Anti-Rabbit IgG (Invitrogen A21206) and Alexa Fluor 555 Anti-Mouse IgG (Invitrogen A31570). Slides were mounted with DAPI (Biotium 40043). All slides were imaged with a Leica DM6B microscope.

### RNA and protein extraction

For mice, following euthanasia, mice were weighed, photos taken, and tails snipped for post-harvest confirmation of genotyping. Skin was shaved (RNA) or shaved and naired (protein), dissected, and underlying fat pad was removed by scalpel scraping. The resulting tissue was floated dermis side down in 1x dispase (5U/ml; Corning 354235) in phosphate-buffered saline (PBS) for 50 min at 37°C. The epidermis was then dissociated from the dermis by scalpel. For RNA, the epidermis was flash frozen in 1mL TRIzol (Invitrogen 10296028) and stored at −80°C. Tissue was homogenized with MP Biomedical Homogenizer and resulting RNA was extracted with RNeasy kit (Qiagen 74104) according to manufacturer’s protocol. For protein, the epidermis was scraped directly into cold PBS and centrifuged at 4°C for 10 min at 2500 rpm. An appropriate volume of protein lysis buffer (Cell Signaling Technology 9803) containing protease inhibitors was added to the resulting pellet depending on size. The mixture was then homogenized, sonicated, rotated at 4°C for 10 min, and then centrifuged at 4°C for 10 min at full speed. The resulting supernatant was frozen and stored at −80°C.

For RNA and protein extraction from cells, cells were trypsinized and pelleted by centrifugation 4°C for 10 min at 2000rpm. Pellets were washed 1x with 1 mL cold PBS and centrifuged at 4°C for 2 min at full speed. For RNA extraction, the resulting pellet was passed through a Qia Shredder column and then RNA was extracted with RNeasy kit (Qiagen 74104) according to manufacturer’s protocol. For protein extraction, protein lysis buffer (Cell Signaling 9803S) containing a protease inhibitor cocktail was added to the cell pellet, and the mixture was homogenized, sonicated, rotated at 4°C for 10 min, and then centrifuged at 4°C at full speed for 10 min. Lysates were quantified using the Bradford assay. Frozen lysates were stored at −80°C.

### Quantitative RT-PCR (qPCR)

Following RNA extraction, up to 1000μg of RNA was used to make complementary DNA using a High-Capacity cDNA Reverse Transcription Kit (Applied Biosystems 4368814) according to the manufacturer’s protocol. Afterwards, qPCR was performed using a PowerSYBER Green PCR Master Mix (Applied Biosystems 4367659) mixed with diluted cDNA and 10μM forward + reverse primer mix. The qPCR was run on a ViiA 7 Real-Time PCR System (Applied Biosystems) using ΔΔCt (cycle threshold) settings. Afterwards, Ct values were normalized to beta-actin, then to the average normalized values of the control samples, and then the 2^−ΔΔCT^ method was applied to obtain the relative fold change in expression. Student’s t-test or multiple unpaired t-tests were used on average fold change values for comparison. Primers used for qPCR are listed in Supplementary Table 5.

### RNA sequencing (RNA-seq) library prep, and analysis

RNA-seq libraries were prepared with the NEBNext poly(A) Magnetic Isolation Module (New England Biolabs (NEB), E7940L) followed by the NEBNext Ultra Directional RNA library preparation kit for Illumina (NEB E7420L/E7760L) according to the manufacturer’s protocol. Quality was assessed with an Agilent BioAnalyzer 2100 and quantified with the Library Quant Kit for Illumina (NEB E7630L). Libraries were denatured with 0.2N NaOH, diluted to 1.8pM and sequenced with the NextSeq500 platform using 75-base-pair (bp) single-end reads. All RNA-seq read alignment was performed using Illumina RNA-seq alignment software (v 2.0.1). Briefly, RNA STAR aligner under default settings (v2.6.1a) was used to map reads to Mus musculus University of California Santa Cruz (UCSC) mouse mm10 reference genome or Homo sapiens human hg19 reference genome dependent on the samples used (54). Transcripts per million (TPM) generation and differential expression analysis was performed on aligned reads using Illumina RNA-seq differential expression software (DESeq2, v 1.0.1) (55). Statistical significance was obtained using an adjusted p-value (padj) < 0.05. Log2FoldChange cut-offs are as indicated in figure legends. GO analyses were performed using g:Profiler’s g:GOSt functional profiling at https://biit.cs.ut.ee/gprofiler/gost to determine statistically overrepresented GO terms under category “biological process”. Plotted GO terms represent top driver terms ordered by padj as highlighted by g:Profiler’s default “highlight drivers” function. KEGG pathway analyses were also conducted with g:Profiler. GO term figures and volcano plots were generated using R package ggplot2. Chord plots were generated using R package circlize. Heatmaps were generated using normalized TPM values with k-means hierarchical clustering using R package pheatmap.

### Human scRNAseq analysis

Keratinocyte gene expression was examined in a published integrated scRNA-seq atlas of healthy human skin (273,178 cells from 85 donors across 14 studies; Zenodo, doi:10.5281/zenodo.16795569) (Restrepo et al., 2026). Using the authors’ cell-type annotations, we analyzed basal (n = 35,398 cells), spinous I (n = 47,671), spinous II (n = 9,080) and granular (n = 3,520) keratinocytes from 83 donors. Log-normalized expression values provided with the atlas were plotted in R with Seurat and ggplot2. Violin plots show the distribution across cells, with an inner boxplot and the mean shown as a black diamond.

### Lipid extraction from cells

After treatment, adherent cells were washed twice with lipidomics-grade normal saline and plates were stored at −80°C until extraction. Cell number was determined for each plate at harvest. Lipids were extracted by a methyl tert-butyl ether (MTBE) method. To each plate, 1 mL of cold 80% methanol and 20 µL of internal standard mixture were added. The internal standard mixture was SPLASH LIPIDOMIX (Avanti Polar Lipids 330707) diluted 1:1 with Ceramide/Sphingoid Internal Standard Mixture I (Avanti Polar Lipids LM6002), providing 24 deuterated and odd-chain standards per sample (Supplementary Table 6). Cells were scraped into Eppendorf tubes, pulse sonicated in two rounds of 2 x 30 s pulses on ice and incubated on ice for 20 min. Controls carried through the procedure were a blank extraction without internal standard, internal standard extracted from 1 mL of 80% methanol to assess extraction efficiency, and internal standard dried without extraction. Homogenates were transferred to 10 mL screw-cap glass Pyrex tubes, the Eppendorf tubes were rinsed with 0.2 mL methanol, and 5 mL MTBE was added. Tubes were vortexed for 30 s and shaken on high for 30 min. Water, 1.2 mL, was added, and tubes were vortexed for 30 s and centrifuged for 10 min at 2,000 rpm ([insert rotor and relative centrifugal force]). The upper organic layer was transferred to a conical glass tube and dried under nitrogen. *Each extract was reconstituted in MTBE/methanol (1:3, v/v) at a volume proportional to the cell number of that plate, 2.78 x 10^-4^ µL per cell, giving 100 to 650 µL across this sample set, with 100 µL used for the lowest cell number.* Samples were vortexed for 30 s, sonicated in a water bath for 10 min and centrifuged at room temperature for 10 min. Because the reconstitution volume was proportional to cell number, the concentration of an endogenous lipid delivered to the instrument is independent of cell number and proportional to its abundance per cell; *peak areas are therefore reported on a per-cell basis without further normalization*. A pooled quality control sample was prepared from 20 µL of each of the 45 extracts and divided across five autosampler vials so that repeat quality control injections were not drawn from a single vial. For analysis, 50 µL of each sample was transferred to a glass HPLC vial.

### LC-HRMS lipidomics and data analysis

Lipids were separated by the method described previously (Wang et al., 2022). Briefly, separation used an Accucore C18 HPLC column (2.1 mm x 100 mm, 2.6 µm particle size; Thermo Scientific) on an UltiMate 3000 quaternary UHPLC with a refrigerated autosampler at 10°C and the column heater set to 35°C. Solvent A was 1/1 acetonitrile/water with 10 mM ammonium formate and 0.1% formic acid. Solvent B was 10/88/2 acetonitrile/isopropanol/water with 2 mM ammonium formate and 0.02% formic acid. The flow rate was 0.4 mL/min and the gradient was 90% A at 0 min, 90% A at 1 min, 60% A at 4 min, 25% A at 12 min, 1% A at 21 min, 1% A at 24 min, 90% A at 24.1 min and 90% A at 28 min. Column effluent was diverted to the mass spectrometer from 2 to 23 min and to waste for the remainder of the run. Injections of 2 µL were analyzed on a Q Exactive HF hybrid quadrupole-Orbitrap (Thermo Scientific) operated in positive ion mode and separately in negative ion mode, Samples were analyzed in randomized order, bracketed by pooled quality control injections. Data acquisition was in Full Scan/ddMS2 mode, with full scan for quantification alternating with data-dependent MS2 of the top 10 precursors for identification, using HCD at 30, 45 or 60 eV [insert full scan resolution, AGC target, maximum injection time and scan range]. External mass calibration was performed with the standard calibration mixture approximately every three days. Extraction blanks prepared with solvent in place of cell homogenate were used to build an exclusion list with a feature intensity threshold of 1 x 10^5^. Untargeted analysis and targeted peak integration were performed with LipidSearch 5.0 (Thermo Scientific). Internal standard peaks were excluded from endogenous lipid tables before analysis. Each of 5 donors contributed 3 technical replicate injections per condition; technical replicates were averaged, and comparisons were made across the 5 donors, paired by donor. Heatmaps were generated from AUC values using the pheatmap package in R.

### Human epidermal equivalents (HEEs)

HEEs were generated as previously described with adaptations (Pavel et al., 2021). Briefly, NHEKs were seeded onto transwell inserts (Millipore PTHT12H48), allowed to proliferate in NHEK media for 3 days. Then media was switched to 70% Epithelial 3D Airlift Media (CnT-PR-3D) and 30% high-glucose DMEM. Cultures were air-lifted the following day (Day 5) and maintained with air-liquid interface for 5 days with differentiation media supplied to the basal chamber every 48 hours. Cultures were harvested at Day 10. RSL3 or vehicle were added to the basal chamber at Day 4 and refreshed every 48 hours until harvest.

### Statistics

Data analyses were conducted using either R (v4.1.1 or 4.3.3) or GraphPad Prism (v10.2.2). A p-value < 0.05 was considered statistically significant. Details of each statistical test can be found in Materials and Methods and specific statistical tests are listed in the figure legends. All One-way ANOVAs were done with a multiple comparison analysis as well to obtain significance for each group comparison. All experiments were repeated to contain at least 3 biological replicates per condition.

---

**Supplementary Figure 1.**
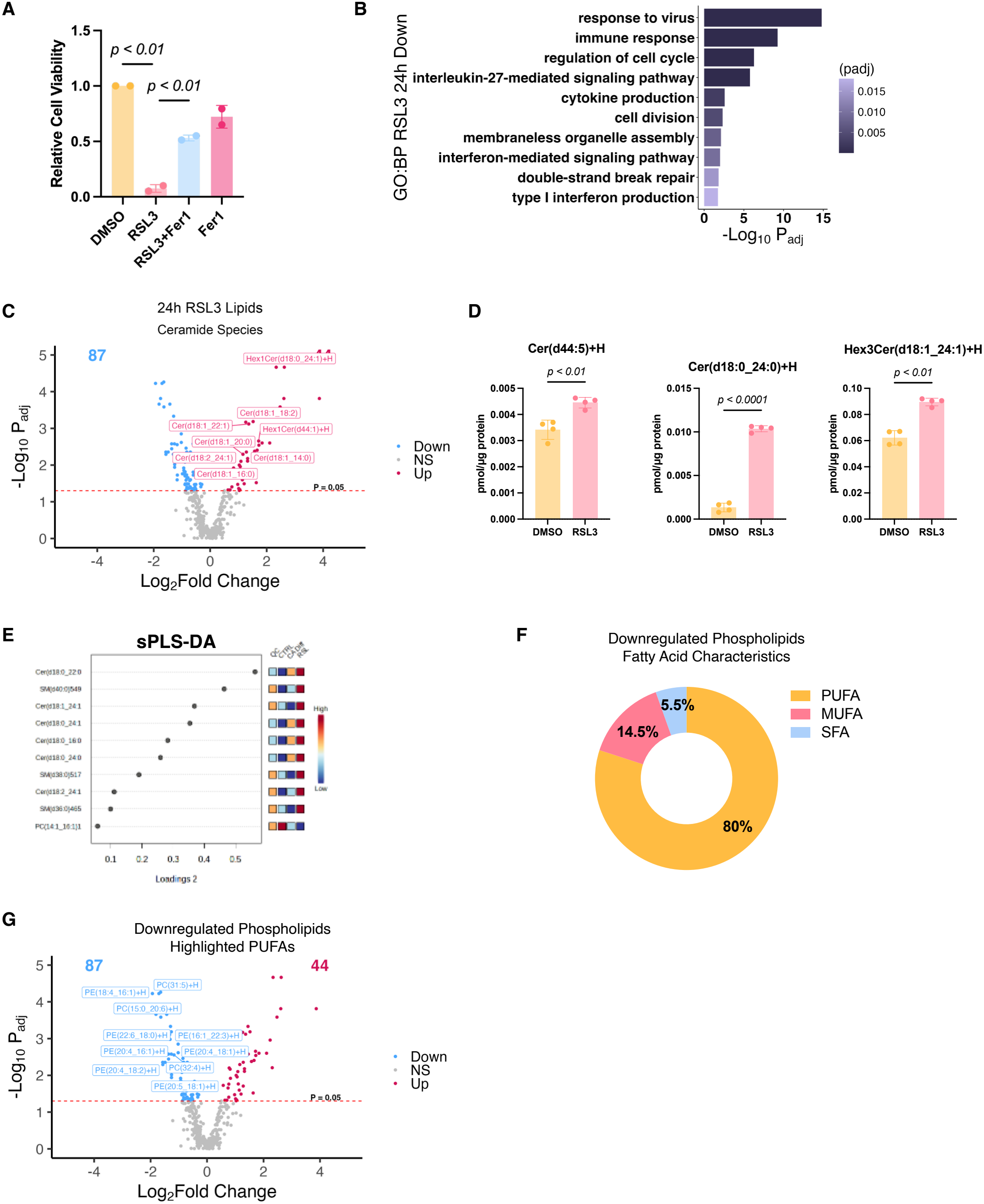
Transcriptional and lipidomic profiles of lipid peroxide accumulation reflect cornification processes. (**a**) Relative cell viability (normalized to DMSO from same donor) in NHEKs treated with DMSO, RSL3, RSL3 + Fer-1, or Fer-1 for 24h. One-way ANOVA. (**b**) GO analysis of downregulated genes in NHEKs treated with RSL3 for 24h. See Figure1c. (**c**) Volcano plot of differentially enriched lipids from lipidomics of vehicle or RSL3-treated NHEKs for 24h. Ceramides highlighted (**d**) Quantification of ceramide or hexosylceramide species from lipidomics of vehicle or RSL3-treated NHEKs for 24h. Student’s unpaired t-test. (**e**) sPLS-DA on PC2 separating QC (quality control), CTRL (vehicle - DMSO treated 24h), CADiff (6 day calcium differentiated), and RSL (RSL3-treated 24h). (**f-g**) Fatty acid characteristics of downregulated phospholipids volcano plot of differentially enriched lipids from lipidomics of vehicle or RSL3-treated NHEKs for 24h. PUFAs highlighted. PUFA = polyunsaturated fatty acid, MUFA = monounsaturated fatty acid, SFA = saturated fatty acid. RSL3 and Fer-1 = 1μM. Log2FC cutoffs = 0.5. padj = adjusted p-value. Data represented as mean ± SD. Each dot represents an individual human donor: for (a), n = 2 donors per condition; for (b-g), n = 4 donors per condition.

**Supplementary Figure 2.**
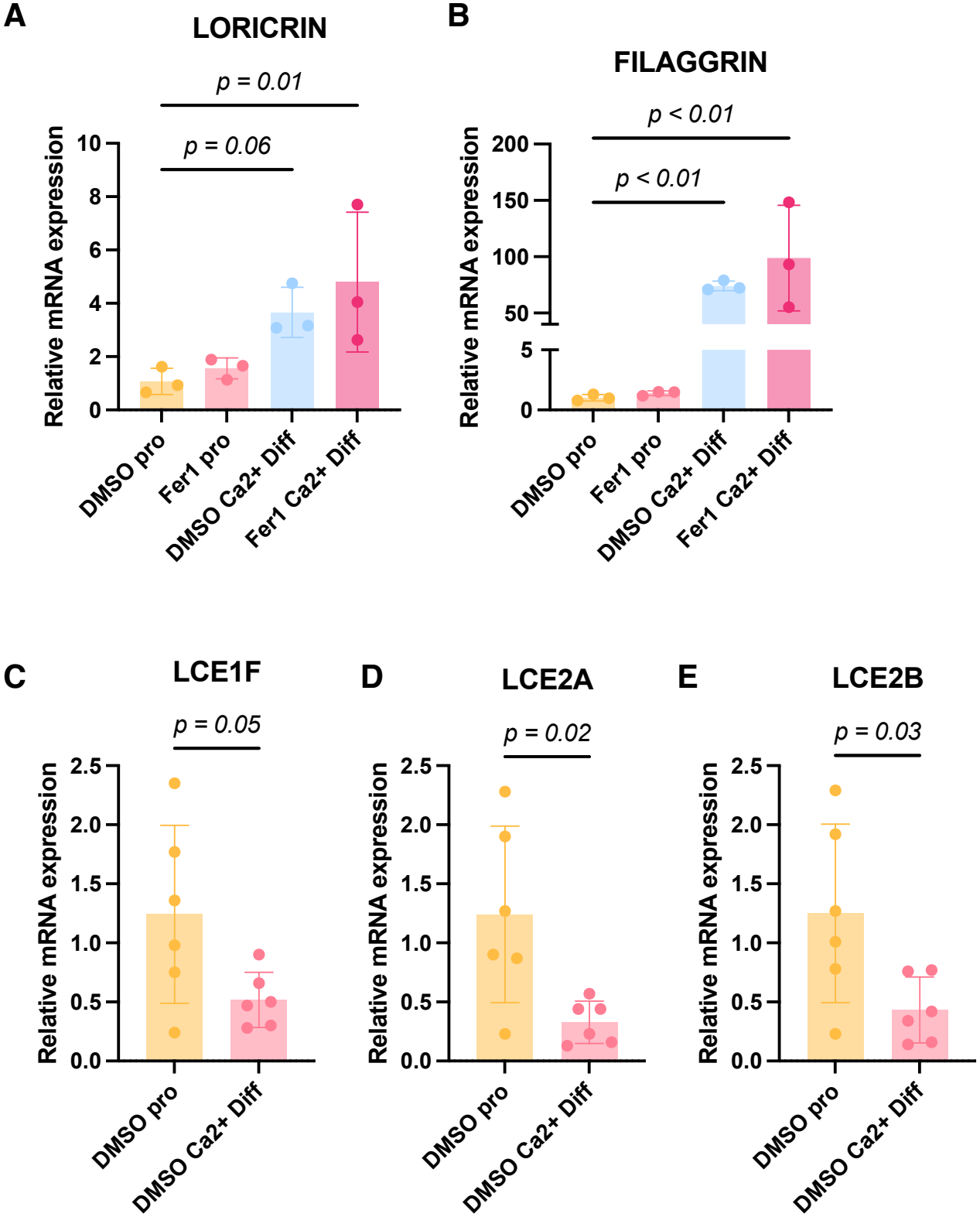
Calcium induced differentiation is distinct from lipid peroxide induced differentiation. (**a-b**) qPCR for differentiation gene *LORICRIN* or *FILAGGRIN* in 24-hour proliferating (pro) and 6-day calcium differentiated (Ca2+ Diff) NHEKs treated with DMSO or Fer-1. One-way ANOVA. (**c-e**) qPCR for cornified envelope gene *LCE1F, LCE2A,* or *LCE2B* in 24-hour proliferating and 6-day calcium differentiated NHEKs treated with DMSO. Student’s unpaired t-test. Fer-1 = 1μM. Data represented as mean ± SD. Each dot represents a human donor: for (a-b), n = 3 donors per condition; for (c-e), n = 6 donors per condition.

**Supplementary Figure 3.**
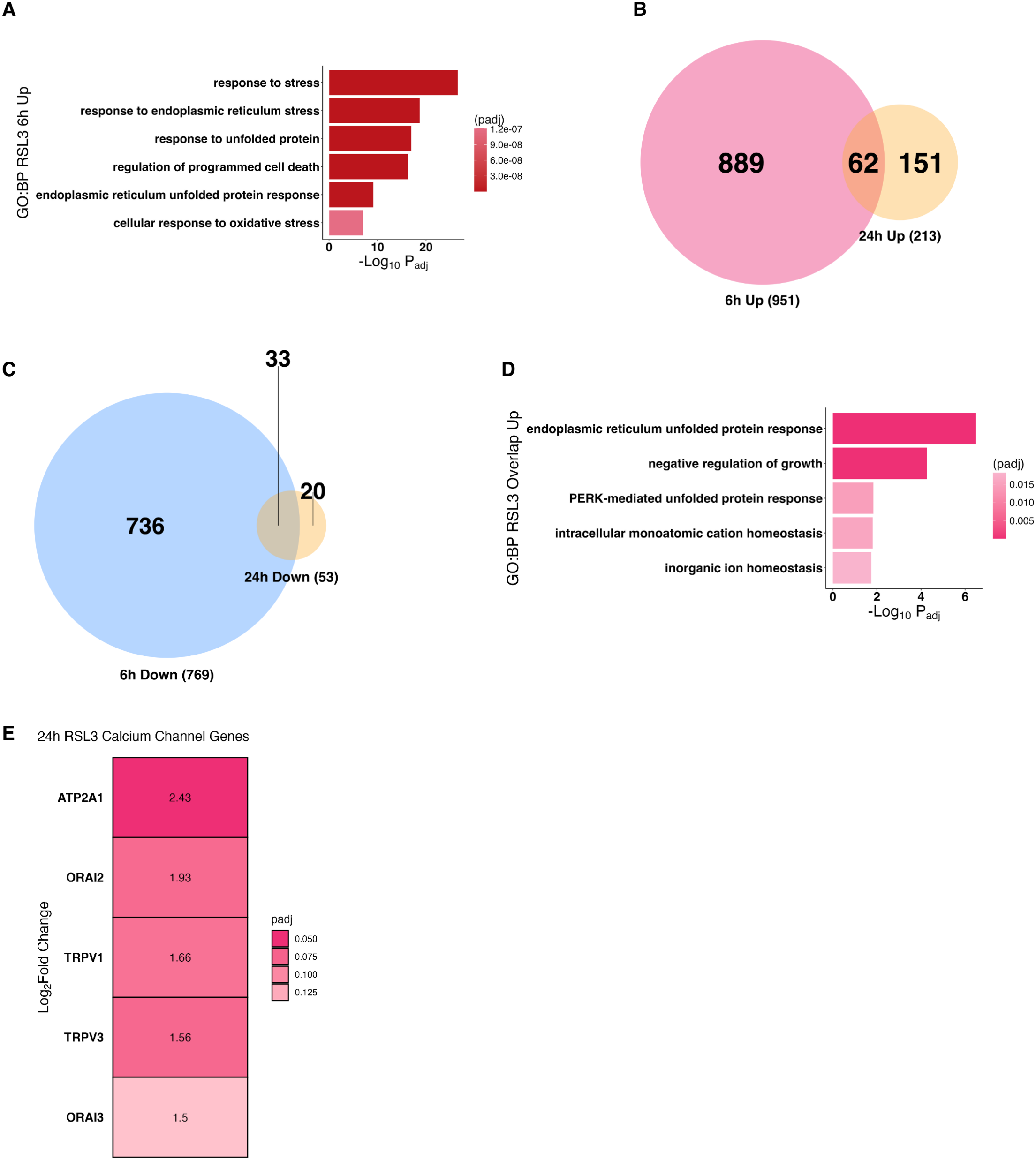
Transient and prolonged GPX4 inhibition converge on ER stress. **(a)** GO analysis for upregulated genes in NHEKs treated with RSL3 for 6 hours. See Figure 2A. **(b)** Overlap in genes upregulated in NHEKs treated with RSL3 over DMSO for 6h and 24h. (**c**) Overlap in genes downregulated in NHEKs treated with RSL3 over DMSO for 6h and 24h. (**d**) GO analysis from overlap in (b). (**e**) Heatmap of select calcium channel genes in NHEKs treated with RSL3 for 24h. padj = adjusted p-value. RSL3 = 1μM. For (a-e), n = 4-5 donors per condition.

**Supplementary Figure 4.**
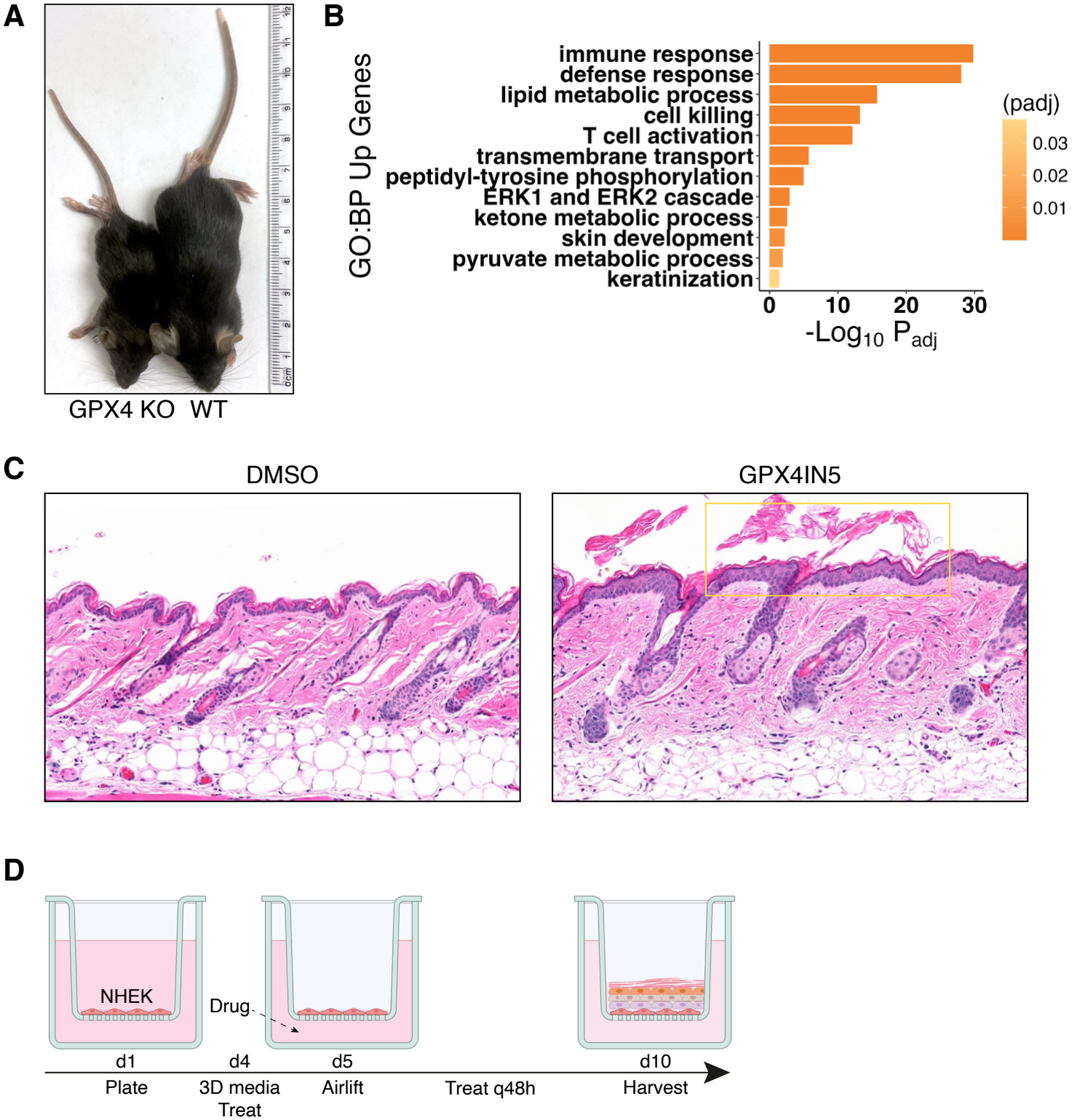
GPX4 inhibition in stratified epidermis induces differentiation. (**a**) Representative H&E of WT and *Gpx4* KO mice at 3 weeks of age. (**b**) GO analysis of upregulated genes from bulk RNA-seq of WT and *Gpx4* KO mice epidermis. See Figure 2i. (**c**) Representative H&E of WT mice treated topically with DMSO or GPX4-IN5 once daily for 5 days. Yellow box depicts hyperkeratotic stratum corneum. (**d**) Schematic of HEE generation and treatment. GPX4-IN5 = 500μM. For (a), image representative of at least 4 independent litters; for (b) n = 6 mice per genotype; for (c), n = 4 mice per group.

**Supplementary Table 1 - RNAseq DMSO 24h vs RSL3 24h (associated csv file).**

**Supplementary Table 2 - RNAseq DMSO 6h vs RSL3 6h (associated csv file).**

**Supplementary Table 3.** Antibodies used for immunoblotting.

| **Antibody** | **Supplier** | **Catalog #** | **Host** | **Dilution** |
|---|---|---|---|---|
| **ACTIN** | Cell Signaling | 4970S | Rabbit | 1:10000 |
| **4-HNE** | Abcam | 4645 | Rabbit | 1:500 |
| **SLC7A11 D2M7A** | Cell Signaling | 12691 | Rabbit | 1:500 |
| **GPX4** | Abcam | 125066 | Rabbit | 1:1000 |
| **ATF4** | Cell Signaling | 11815s | Rabbit | 1:1000 |
| **p-EIF2a** | Cell Signaling | 3398T | Rabbit | 1:1000 |
| **CHOP** | Cell Signaling | 2895T | Mouse | 1:1000 |

**Supplementary Table 4.**
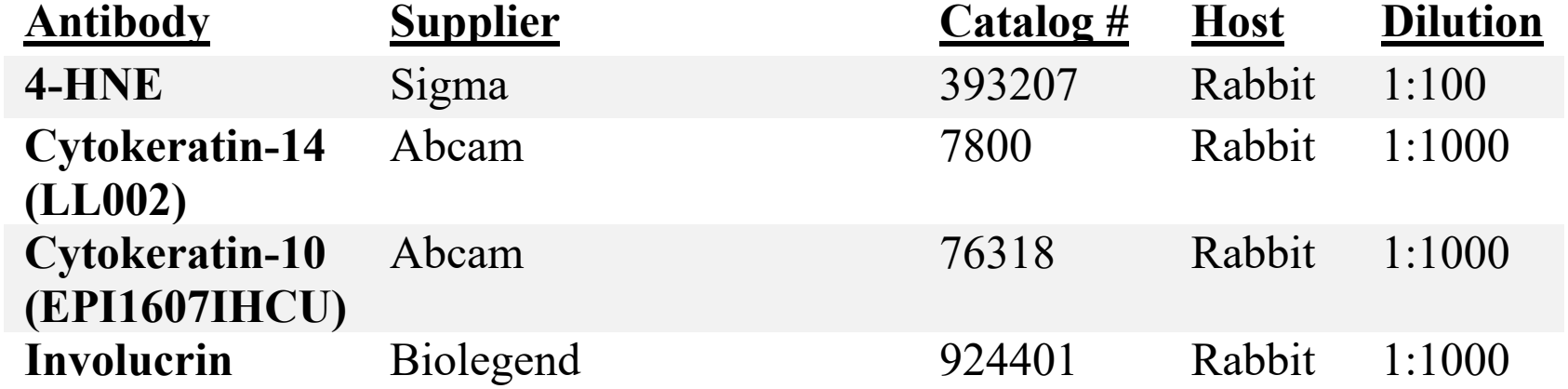
Antibodies used for immunofluorescence staining.

**Supplementary Table 5.**
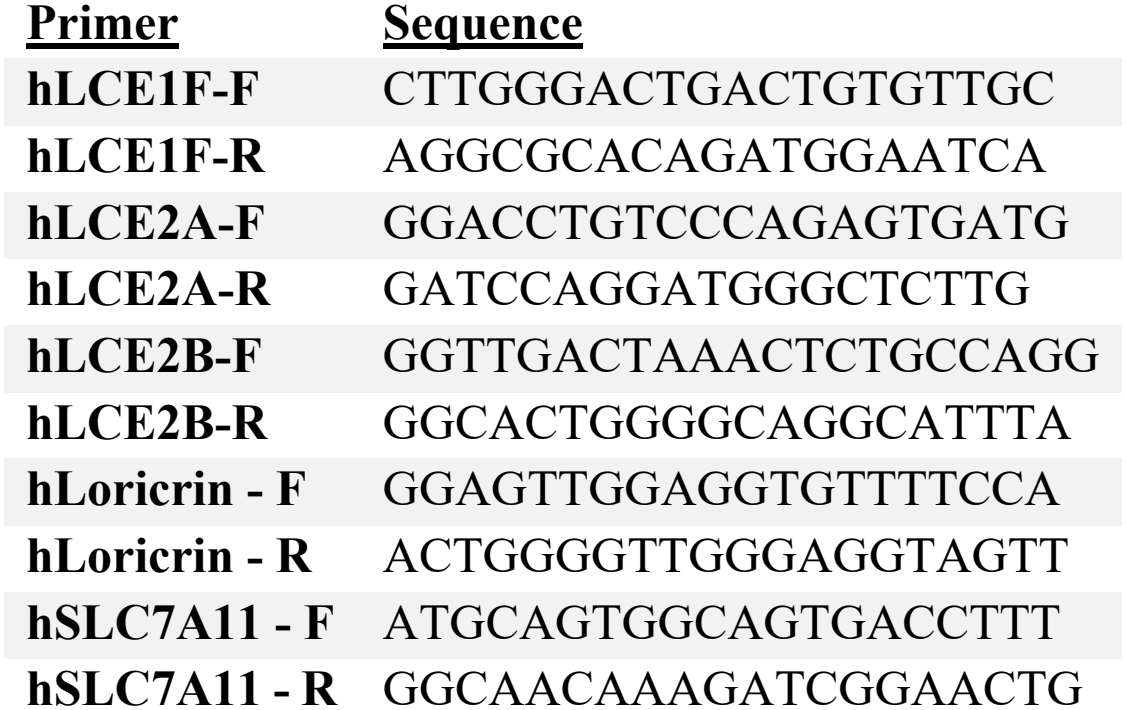
Primers used for qPCR.

**Supplementary Table 6 - Lipidomics (associated Excel file).**

